# Inducible nucleoporin blockades reveal distinct nuclear import pathways which differentially impact post-nuclear import steps of infection

**DOI:** 10.64898/2026.12.07.772043

**Authors:** Adarsh Dharan, Andres Garcia, Abygale Ahn, Edward M. Campbell

**Affiliations:** Department of Biology, Indiana University, Bloomington, IN 47405; Feinberg School of Medicine, Northerwestern University, Chicago, IL, 60611; Department of Microbiology and Immunology, Loyola University, Maywood, IL 60153

## Abstract

To enter the nucleus during infection, the HIV-1 capsid facilitates interactions with constituents of nuclear pore complex (NPC) to promote nuclear entry and trafficking to preferred integration sites. It is known that altering the ability of capsid to engage specific host factors during infection can alter the nuclear import pathway and post-nuclear trafficking of the core prior to integration, although the nature of these pathways remains poorly understood. To better understand these pathways, we adapted our previously established NPC blockade system to allow inducible dimerization of individual nucleoporins located throughout the NPC basket. Using this approach, we observed that the ability of the viral capsid to interact with cyclophilin A and CPSF6 influenced the sensitivity of HIV-1 to numerous blockades. Surprisingly, the inhibition of infection did not always reflect a defect in nuclear entry. Perturbation of certain nucleoporins affected viral integration, while others altered the distribution of viral complexes within the nucleus and reduced viral gene expression without significantly affecting integration. These findings provide evidence that some nuclear import pathways influence the subsequent fate of the viral genome inside the nucleus.

**Significance:** The nuclear pore complex (NPC) plays a critical role in HIV-1 infection, particularly in nondividing cells, where the virus must cross an intact nuclear envelope. Our findings suggest that the contribution of the NPC to HIV-1 infection extends beyond nuclear transport. By perturbing the nuclear import pathways utilized by HIV-1, we show that successful nuclear entry does not necessarily lead to efficient viral gene expression. These findings provide new insights into how the nuclear import pathway utilized by HIV-1 may influence the subsequent fate of the viral genome within the nucleus.

## Introduction

The ability to infect nondividing cells distinguishes human immunodeficiency virus type 1 (HIV-1) and related lentiviruses from other members of the retrovirus family that depend on cell division and nuclear envelope breakdown for infection. This ability is largely determined by the viral capsid (CA) protein (1, 2), which assembles into a conical core containing the viral genome and associated viral proteins (3). The assembled CA lattice, hereafter referred to as the capsid, mediates nuclear import through interactions with components of the nuclear pore complex (NPC) and other cellular host factors (3–5). Recent studies have shown that intact or nearly intact capsids can traverse the NPC and that the NPC scaffold can undergo structural changes during capsid passage (6–11). These findings highlight the importance of understanding how the capsid engages individual components of the NPC during nuclear entry.

NPCs are large macromolecular assemblies composed of approximately 30 different nucleoporins (Nups) that regulate selective transport between the nucleus and cytoplasm. This selective transport is mediated largely through interactions between nuclear transport receptors and phenylalanine-glycine (FG) repeat domains present in several Nups (12, 13). Recent studies have demonstrated that the HIV-1 capsid can directly engage FG repeats (14, 15) and enter the selective transport environment of the NPC, exhibiting properties similar to those of cellular nuclear transport receptors (16, 17). A conserved binding pocket within the capsid lattice mediates interactions with certain FG-Nups, cleavage and polyadenylation specificity factor 6 (CPSF6) and is also targeted by the capsid inhibitor lenacapavir (18–20). However, mutations that disrupt CPSF6 binding do not necessarily prevent nuclear import or productive infection (21, 22). Similarly, disruption of capsid interactions with cyclophilin A (CypA) alters the requirement for individual Nups without necessarily preventing infection (21, 23, 24). These observations suggest that HIV-1 can enter the nucleus through pathways with different nucleoporin requirements. However, how capsid interactions with CPSF6 and CypA influence the utilization of individual NPC components remains poorly understood.

The nuclear import pathway utilized by HIV-1 can also influence subsequent intranuclear trafficking and integration site selection (4). HIV-1 preferentially integrates into transcriptionally active chromatin, particularly speckle-associated domains (SPADs) (25–27). Capsid interactions with CPSF6 promote trafficking toward nuclear speckles, while LEDGF/p75 contributes to integration targeting within active transcription units (28, 29). Recent work has further demonstrated that the location of capsid uncoating within the nucleus influences integration site selection (30, 31). Our previous work showed that the native nuclear localization sequence (NLS) of CPSF6 is important for HIV-1 intranuclear trafficking and integration targeting, as replacement with heterologous NLSs restored CPSF6 nuclear localization and HIV-1 nuclear import but altered intranuclear viral events (32). These findings suggest a link between nuclear import pathways and subsequent events within the nucleus. An additional consideration is that NPCs are not uniform or static structures. Their composition can vary across cell types and cellular conditions (33–35), and several Nups have functions in chromatin organization and gene regulation that extend beyond nucleocytoplasmic transport (36, 37). Kane and colleagues provided evidence linking NPC heterogeneity to HIV-1 infection and sensitivity to the antiviral factor MX2 (35). This raises the possibility that capsid interactions with host factors influence the utilization of NPCs with different compositions or functional properties. Whether such differences in NPC utilization also influence the subsequent trafficking and fate of viral complexes within the nucleus remains unknown.

To address these questions, we expanded our previously established inducible NPC blockade system (24) to examine the contribution of Nups distributed across different structural regions of the NPC to HIV-1 infection. Using wild-type (WT) HIV-1 and the capsid mutants N74D and P90A, which disrupt binding to CPSF6 and CypA, respectively, we found that the sensitivity of HIV-1 to individual Nup blockades was dependent on the viral capsid and its interactions with these host factors. Interestingly, the effects of Nup blockade were not limited to HIV-1 nuclear entry. Blockade of several Nups reduced viral gene expression without significantly affecting nuclear import or integration. In particular, blockade of NLP1 and NUP93 reduced viral gene expression despite having little effect on nuclear entry or integration. However, blockade of these Nups reduced the association of viral complexes with nuclear speckles. Given that HIV-1 preferentially integrates into speckle-associated domains (SPADs), these observations suggest that individual Nups or the utilization of NPC populations containing or enriched in specific Nups can influence where HIV-1 integrates within the nucleus and how efficiently the integrated viral genome is expressed. Our findings highlight the distinct roles of individual Nups in HIV-1 infection, both during and post nuclear entry.

## Results

### Capsid interactions with CPSF6 and CypA influence HIV-1 sensitivity to NPC perturbation

In our previous study, we demonstrated that inducible dimerization of NUP62 potently inhibited infection by wild-type (WT) HIV-1, whereas the capsid mutants N74D and P90A were less sensitive to this blockade (24). To determine whether this reduced sensitivity was associated with the loss of capsid interactions with their respective host factors, we examined HIV-1 nuclear import kinetics in cells lacking CPSF6 or cyclophilin A (CypA). Using CRISPR/Cas9, we generated CPSF6- and CypA-knockout HeLa cells expressing the inducible NUP62 blockade system (**Fig 1A**). Addition of the homodimerizing drug (HD) has previously been shown to inhibit active transport through NPCs containing the NUP62-DG construct. To monitor nuclear import kinetics, cells were synchronously infected with WT HIV-1, and HD was added at different times following infection (**Fig. 1B**). Infection was measured at 48 hours to determine when the virus became insensitive to NUP62 blockade, providing an estimate of the time frame of nuclear import. In control cells, WT HIV-1 remained sensitive to NUP62 blockade during the early stages of infection but became largely insensitive when HD was added between 6 and 10 hours postinfection (PI), consistent with the time frame of nuclear import observed previously (24) (**Fig. 1B**). In the cases of CPSF6 and CypA KO, the ability of Nup62 dimerization to inhibit infection when induced at 0 hours PI was comparatively less than observed for wt HIV-1 (**Fig 1B and C**). The relative rate at which the viral inoculum became resistant to Nup62 blockade was therefore calculated by using the maximal inhibition (HD at 0 hours PI) and -HD infection level as minima and maxima, respectively. This revealed that the viral inoculum became resistant to Nup62 blockade more quickly in the case of CypA KO and slowed in the case of CPSF6 KO, relative to control infection (**Fig. 1B, 1C**). While these kinetic differences may reflect the ability of these host factors to increase the rate of nuclear import, these data also showed that both CPSF6 and CypA KO reduced the sensitivity of HIV-1 to this nuclear import blockade. When we compared the sensitivity to NUP62 blockade when HD was added immediately following infection (0 h) and maintained this blockade throughout the subsequent infection period, loss of CPSF6 resulted in a modest reduction in sensitivity to NUP62 blockade, whereas deletion of CypA produced a more pronounced effect (**Fig. 1D**).

**Figure 1.**
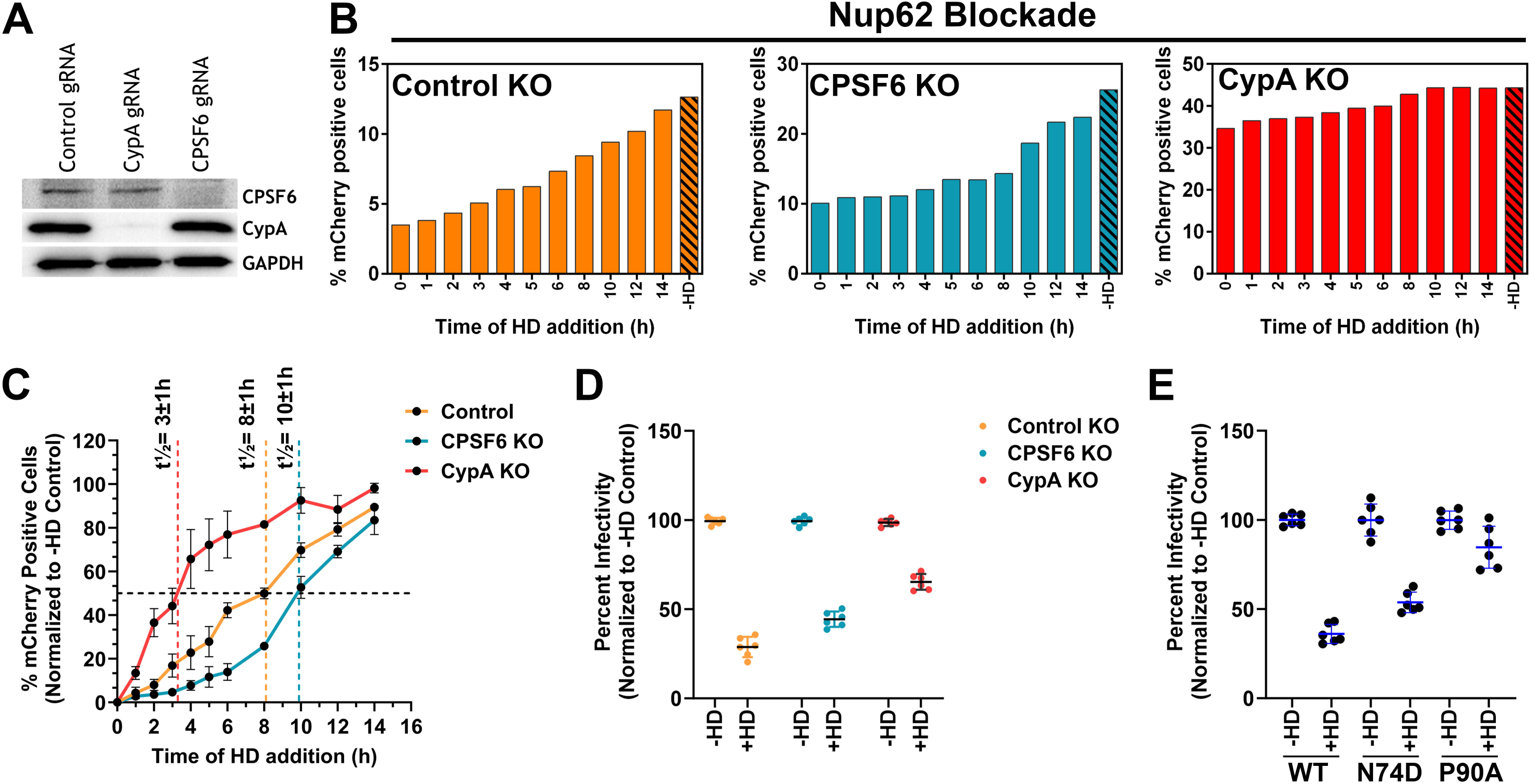
HIV-1 sensitivity to Nup62 blockade is influenced by capsid binding host factors. **(A)** Western blot analysis confirming the knockout (KO) of CPSF6 and CypA in HeLa cells. GAPDH was used as a loading control. **(B)** Nuclear import kinetic (NIK) assay using the Nup62 blockade in control, CPSF6 KO, and CypA KO HeLa cells. The homodimerizing drug (HD) was added at the indicated times following synchronized infection, and infection was measured by quantifying the percentage of mCherry-positive cells 48 hours following synchronized infection. (**C**) Normalized and average data (±SEM) from three independent experiments on NIK assay in control, CPSF6 and CypA KO HeLa cells. Data normalized by setting the baseline (0%) as the maximum inhibition attained by blocking the nuclear pore for 24 h (0h time point) and maximum infection (100%) as the infection attained with no HD treatment (dashed bars). Half time of NIK (t½) for each cell lines are shown in the line graph. **(D)** Sensitivity of Nup62 blockade on HIV-1 infection in control, CPSF6 KO, and CypA KO HeLa cells following 24-hour HD treatment. **(E)** Sensitivity of WT HIV-1 and the capsid mutants N74D and P90A to Nup62 blockade following 24-hour HD treatment. Infectivity in (D) and (E) was normalized to the respective untreated (−HD) controls. Each dot represents an individual measurement. Data are shown as mean ± SD from three independent experiments performed in duplicate, with each dot representing an individual replicate.

Interestingly, the changes in blockade sensitivity observed following CPSF6 or CypA deletion mirrored those previously observed (24) with the capsid mutants N74D and P90A, which disrupt capsid binding to CPSF6 and CypA, respectively (**Fig. 1E**). Thus, disrupting these capsid-host factor interactions, either through capsid mutation or deletion of the corresponding host factor, altered HIV-1 sensitivity to NUP62 mediated blockade. These findings suggest that capsid interactions with CPSF6 and CypA influence the requirements for NPC components during nuclear entry, a finding collaborated earlier from Kewalramani lab (21). This prompted us to extend our analysis to other Nups to determine whether their perturbation would reveal additional differences in the nuclear import pathways utilized by HIV-1.

### Inducible dimerization of individual nucleoporins differentially inhibits WT and infection with capsid mutants

Previous studies have demonstrated that Nup62 dimerization inhibits nuclear import of estrogen receptor (24, 38), which is substantially smaller than an assembled HIV-1 capsid. The ability of HIV-1 to enter the nucleus following disruption of capsid interactions with CPSF6 or CypA therefore suggests that HIV-1 can enter the nucleus via NPCs which are not blocked by Nup62 blockade. Previous studies have also shown that NPC heterogeneity can influence HIV-1 infection and that the requirement for individual Nups varies with capsid sequence and interactions with cellular host factors (21, 35). To examine this further, we generated a collection of nucleoporins (Nups) fused to an inducible dimerization domain (DG), representing components distributed across different structural regions of the NPC (**Fig. 2B**). Localization of the individual constructs to the NPC was confirmed by examining the GFP signal associated with each construct (**Supplementary Fig. 1**). The effects of individual Nup blockades were then examined following synchronized infection of growth arrested HeLa cells with WT, N74D, or P90A (**Fig. 2A**). Dimerization of individual Nups revealed distinct patterns of inhibition among WT, N74D, and P90A HIV-1 (**Fig. 2C-I**). Notably, these differences were observed even among Nups associated with the same structural region of the NPC. For example, although WT HIV-1 was more sensitive to NUP62 blockade, dimerization of other central channel Nups, including NUP54, NUP58, and NUP98, preferentially inhibited N74D and P90A infection while minimally impacting WT infection. This contrasting pattern extended beyond the central channel, with several Nups associated with other NPC regions, including NUP88 (**Fig 2E**) and components of the outer ring, also exhibiting greater inhibition of these capsid mutants. Conversely, blockade of NLP1 (**Fig 2C**), POM121 (**Fig 2D**) and NUP35 (**Fig 2H**) produced patterns resembling those observed with NUP62, with WT HIV-1 showing greater sensitivity and P90A being relatively insensitive to dimerization of these Nups. Together, these findings show that WT and capsid-mutant HIV-1 differ in their sensitivity to blockade of individual Nups. Combined with our observations in CPSF6 and CypA knockout cells, these results suggest that capsid interactions with host factors influence how HIV-1 utilizes NPC components during infection. These findings are also consistent with previous observations by Kane and colleagues (35) on NPC heterogeneity and further support the possibility that HIV-1 can utilize distinct nuclear import pathways with different Nup compositions or requirements.

**Figure 2.**
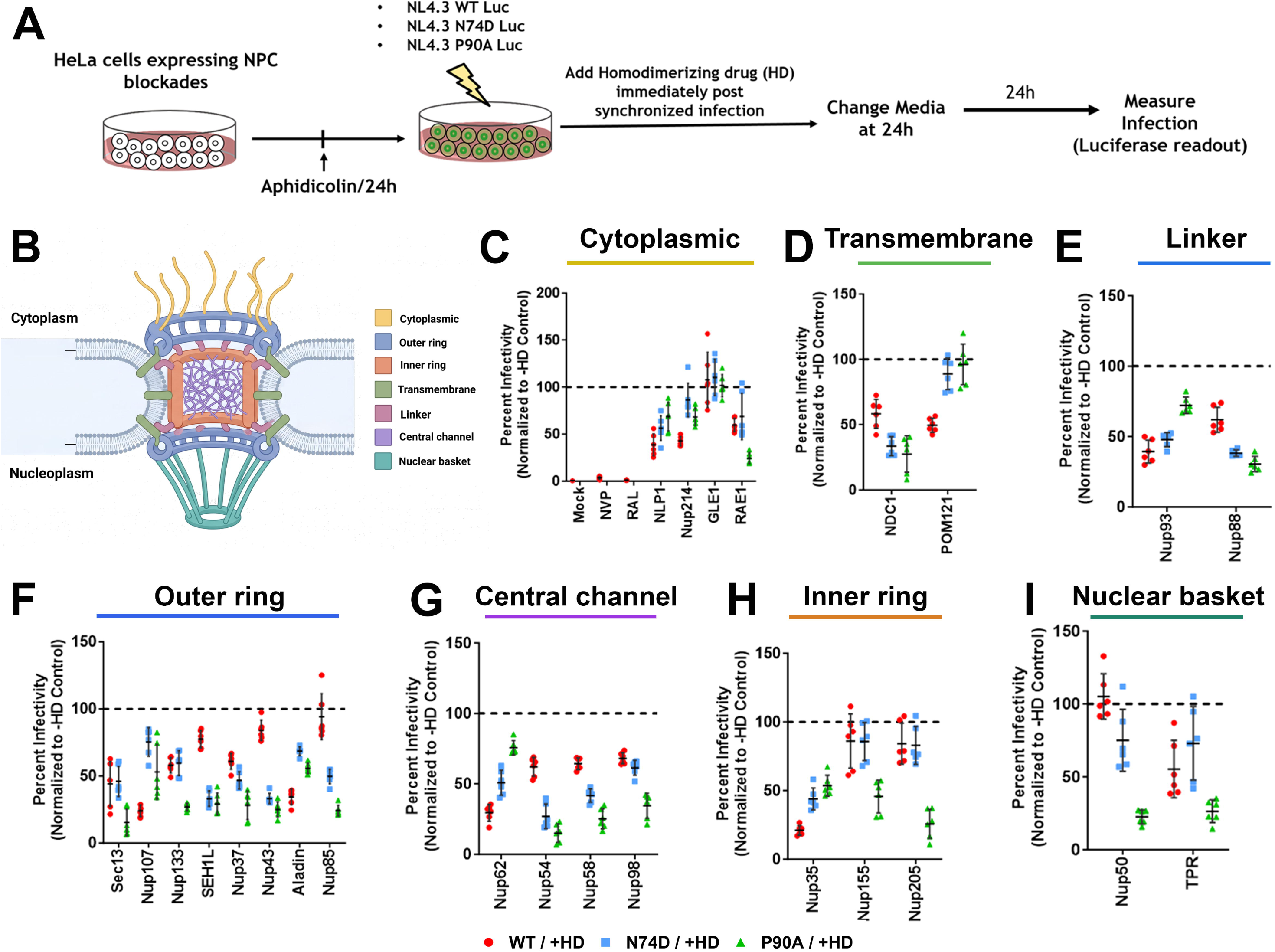
Differential sensitivity of WT HIV-1 and capsid mutants to NPC blockades. **(A)** Schematic of the experimental approach used to assess HIV-1 sensitivity to blockade of individual nucleoporins. Aphidicolin-treated HeLa cells expressing the indicated NPC blockade constructs were synchronously infected with WT (red) HIV-1 or the capsid mutants N74D (blue) and P90A (green). The homodimerizing drug (HD) was added immediately after infection, and infectivity was measured by luciferase activity at 48 h post infection. **(B)** Schematic of a human NPC showing the different subcomplexes and their locations. **(C–I)** Effect of blocking nucleoporins located in the cytoplasmic region (C), transmembrane region (D), linker region (E), outer ring (F), central channel (G), inner ring (H), and nuclear basket (I) on HIV-1 infection. Infectivity was normalized to the respective untreated (−HD) controls. The dashed line indicates 100% infectivity. Each dot represents an individual replicate from three independent experiments performed in duplicate. Error bars represent standard deviation (SD).

### Individual Nup blockades permit nuclear entry while inhibiting reporter gene expression

Having observed distinct sensitivities of HIV-1 to individual Nup blockades, we next examined which stages of infection were affected by these perturbations. We first measured late reverse transcription (RT) products using primers targeting the reporter gene region of the viral genome to assess the completion of reverse transcription. We found that late RT product levels were largely unaffected by dimerization of most Nups, with the exception of NUP98 and NUP107, whose blockade showed modest reduction in late RT product levels (**Supplementary Fig. 2**). These findings suggest that the reduction in infection observed following Nup blockade was generally not associated with defects in reverse transcription.

We next examined nuclear import by HIV-1 with WT CA by measuring 2-LTR circle formation, an indirect marker of viral nuclear entry. As expected, several Nup blockades that reduced viral infection also decreased 2-LTR circle formation (**Fig. 3A**). We performed a Pearson correlation analysis between 2-LTR circle formation and viral gene expression across individual Nup blockades (**Fig. 3B**). The correlation between infectivity inhibition and 2-LTR circle formation was not consistent across all Nups (r=0.45). Notably, dimerization of NLP1, NUP214, POM121, NUP93, NUP35, and Aladin substantially reduced viral gene expression without a corresponding reduction in 2-LTR circle formation (**Fig. 3A and B**). In contrast, NUP62 blockade reduced both 2-LTR circle formation and viral gene expression, consistent with our previous finding that NUP62 blockade prevents HIV-1 nuclear entry (24).

**Figure 3.**
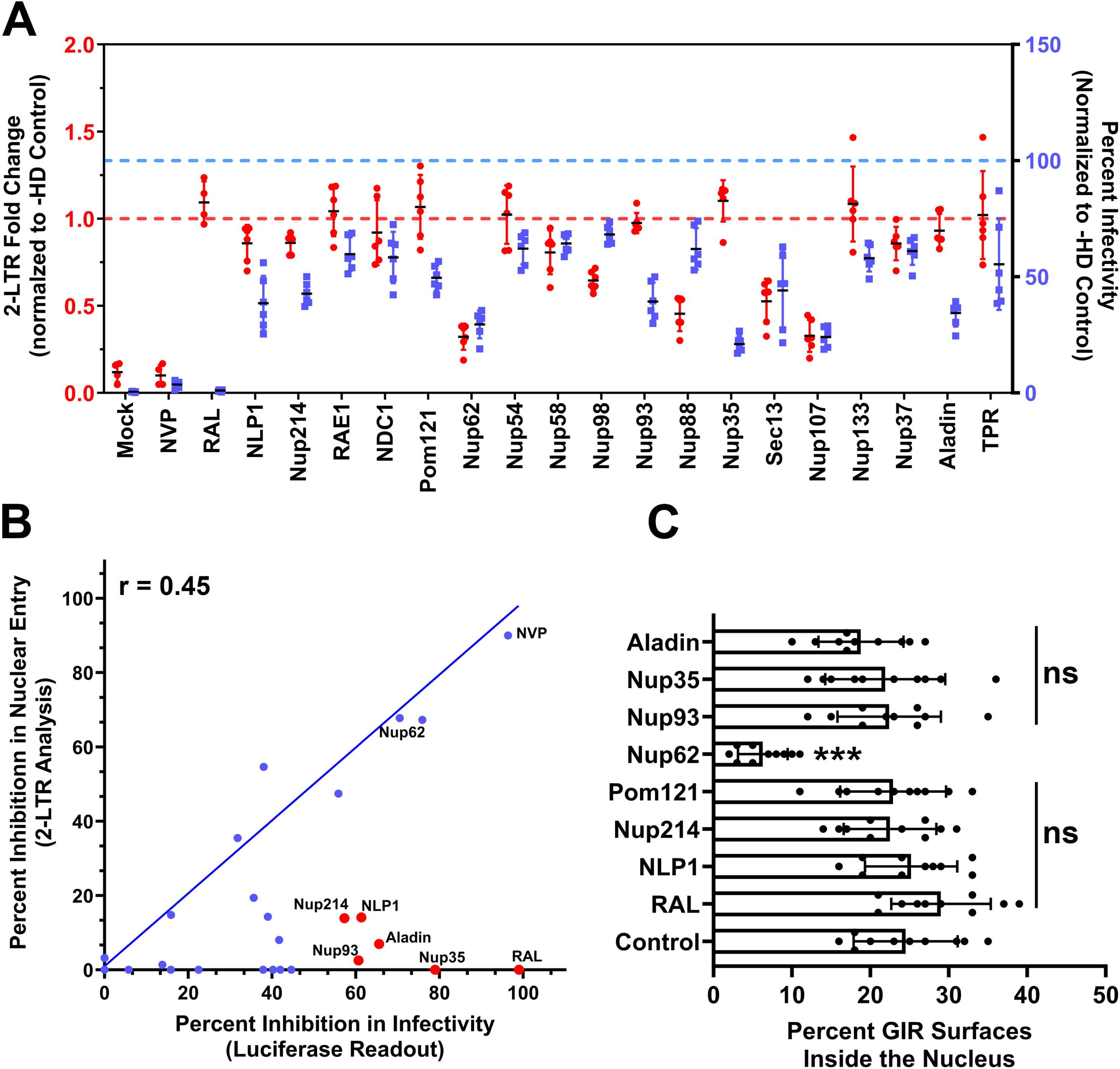
Blockade of specific nucleoporins inhibit HIV-1 infection without substantially affecting nuclear entry. **(A)** Nuclear entry and infectivity of HIV-1 harboring WT capsid were assessed following blockade of the indicated nucleoporins that significantly reduced infectivity in Fig. 2. One set of samples from each infection experiment was harvested 24 h after HD treatment to quantify 2-LTR circles by quantitative real-time PCR (red circles), while the remaining samples were used to measure infectivity by luciferase activity (blue squares). Both measurements were normalized to their respective −HD controls. The red and blue dashed lines indicate the normalized 2-LTR levels (1.0) and infectivity (100%) of the −HD controls. Nevirapine (NVP) and raltegravir (RAL) were included as controls for reverse transcription and integration. **(B)** Correlation between the percent inhibition of nuclear entry and infectivity. Nup blockades that reduced infectivity with minimal effects on nuclear entry are highlighted in red. The Pearson correlation coefficient (r) is indicated. **(C)** Nuclear accumulation of viral complexes was examined for selected Nup blockades that reduced infectivity with minimal effects on nuclear entry. To measure this, HeLa cells were infected with fluorescently labeled HIV-1 containing integrase fused to mRuby (GIR). Following synchronized infection, cells were immediately treated with HD and fixed 8 hours later. The total number of GIR surfaces in each cell and those colocalizing with DAPI were quantified using Imaris. The percentage of nuclear GIR was calculated relative to the total number of GIR surfaces in each cell. In (A), data from three independent experiments performed in duplicate are shown, and error bars represent standard deviation (SD). Data shown in (C) are representative of three independent experiments. ***p<0.001, ns-not significant.

To further corroborate our 2-LTR circle analysis, we monitored the nuclear accumulation of viral complexes by infecting cells with integrase-mRuby labeled HIV-1 on Nup blockades that reduced viral gene expression without substantially affecting 2-LTR circle formation (**Fig 3B**, red dots), along with NUP62 blockade as a control. Consistent with the 2-LTR circle data, nuclear accumulation of viral complexes was largely unaffected following blockade of the selected Nups. In contrast, NUP62 blockade reduced nuclear accumulation of viral complexes, further supporting our previous finding (24) that NUP62 blockade prevents HIV-1 nuclear entry (**Fig. 3C**). These findings indicate that the inhibition of HIV-1 infection following Nup dimerization cannot always be explained by reduced nuclear entry. In particular, the preservation of 2-LTR circle formation despite reduced viral gene expression suggests that perturbation of certain NPC components may affect events occurring after nuclear import. This raised the possibility that individual Nups influence not only HIV-1 nuclear entry but also subsequent intranuclear trafficking and the establishment of productive infection.

### Nup blockades that preserve HIV-1 nuclear entry differentially affect viral integration

Our analysis of 2-LTR circle formation showed that blockade of several Nups reduced HIV-1 gene expression without significantly affecting nuclear import. Since nuclear entry is followed by trafficking of viral complexes within the nucleus and integration into host chromatin, we next examined whether these blockades affected viral integration. For this analysis, we selected Nups whose blockade reduced viral gene expression but did not significantly alter 2-LTR circle formation (**Fig 3B**) along with Nup62 (reduced 2-LTR levels) and Nup43 (no infectivity defect) as controls. We measured viral integration using a modified Alu nested PCR assay to determine whether the reduction in gene expression was associated with a defect in integration (**Fig. 4**). We found that these Nup blockades had different effects on viral integration. Aladin blockade reduced integration close to Alu repeats (**Fig 4C**) despite relatively unchanged 2-LTR circle formation (**Fig 4B**), suggesting that viral nuclear entry was not the primary step affected under this condition. Instead, the reduction in viral gene expression (**Fig 4A**) may be associated with a defect at or before integration. In contrast, blockade of NLP1 and NUP93 did not significantly reduce integration associated products close to Alu repeats (**Fig 4C**), although viral gene expression was substantially decreased (**Fig. 4A**). This was particularly interesting because the levels of both 2-LTR circles (**Fig 4B**) and integration associated products (**Fig 4C**) remained relatively unchanged following dimerization of these Nups. Thus, the reduction in viral gene expression could not be explained by a corresponding decrease in nuclear import or integration. These results show that Nup blockades that have little effect on nuclear import can still affect later stages of HIV-1 infection. While Aladin blockade reduced viral integration, NLP1 and NUP93 blockades primarily affected viral gene expression (**Fig 4A**) without a measurable reduction in integration, as measured by Alu PCR (**Fig 4C**). This suggests that dimerization of specific NPC components prevent functional nuclear import leading to reduced gene expression, but under these conditions, nuclear import and even integration can occur, depending on the NPC blockade utilized. However, as measured by subsequent gene expression, these nuclear import pathways utilized in these contexts are not fully functional. We therefore examined whether these Nup blockades altered the localization of HIV-1 within the nucleus, which could contribute to the differences observed in viral gene expression.

**Figure 4.**
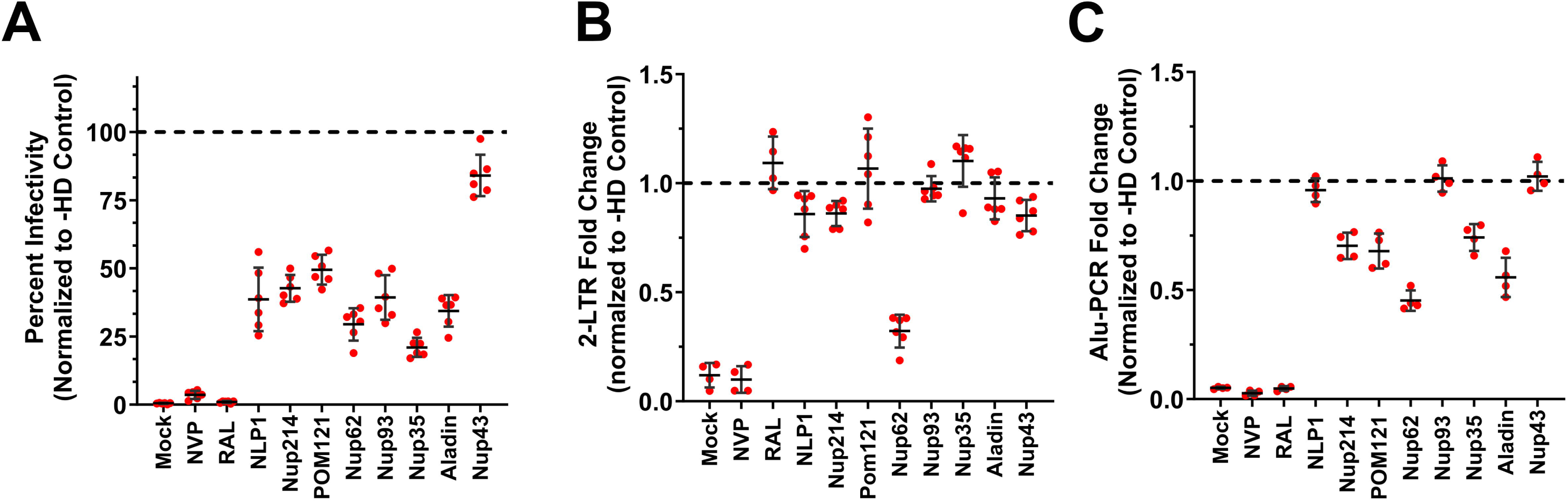
Blockade of specific nucleoporins impairs HIV-1 infection at distinct post-nuclear entry steps. Selected nucleoporin blockades that reduced infectivity without substantially affecting 2-LTR circle formation (Fig. 3) were further examined for their effects on HIV-1 integration. Following synchronized infection, HeLa cells were immediately treated with HD. **(A)** Infectivity was measured by luciferase reporter activity, **(B)** nuclear entry by quantifying 2-LTR circles using quantitative real-time PCR, and **(C)** integration using a modified Alu nested PCR assay. All measurements were normalized to their respective −HD controls, as indicated by the dashed lines. Nevirapine (NVP) and raltegravir (RAL) were included as controls. Data from three independent experiments performed in duplicate are shown, with each dot representing an individual replicate. Error bars represent standard deviation (SD).

### Nup blockade alters HIV-1 localization relative to nuclear speckles

Our integration analysis showed that blockade of NLP1 and NUP93 reduced viral gene expression without significantly affecting nuclear import or integration (**Fig 4**). We next examined whether these Nups influenced HIV-1 trafficking within the nucleus. Previous studies have shown that HIV-1 preferentially integrates into transcriptionally active chromatin near nuclear speckles (26), referred to as speckle-associated domains (SPADs), and that capsid interactions with CPSF6 are important for trafficking to these regions (28, 29). We also recently showed that the nuclear localization sequence of CPSF6 influences HIV-1 intranuclear trafficking and integration site selection (32). Since the position of viral complexes within the nucleus is associated with integration site selection (26, 29, 39), we examined whether Nup blockade altered HIV-1 localization relative to nuclear speckles. For this analysis, we focused on Nups whose blockade reduced viral gene expression without significantly affecting 2-LTR circle formation or viral integration. We monitored the localization of HIV-1 complexes relative to SC35-positive nuclear speckles to determine whether these blockades affected viral positioning within the nucleus (**Fig. 5**). We focused on NLP1 and NUP93, as blockade of these Nups reduced viral gene expression without a detectable effect on nuclear entry or viral integration (**Fig 4**). We found that blockade of these Nups reduced the association of HIV-1 complexes with SC35-positive nuclear speckles (**Fig. 5A and B**). We also examined the other Nup blockades that reduced viral gene expression but had little effect on nuclear entry (**Fig 3C**). Quantification revealed a significant reduction in the association of viral complexes with nuclear speckles following blockade of these Nups (**Fig. 5B**). Furthermore, Pearson correlation analysis revealed a strong positive correlation (r = 0.81) between the association of HIV-1 complexes with nuclear speckles and viral gene expression (**Fig. 5C**). Together, these findings show that certain Nup blockades alter HIV-1 localization relative to nuclear speckles even when nuclear entry and integration are relatively unaffected. This suggests that the NPC components involved in HIV-1 nuclear entry may also influence subsequent viral trafficking within the nucleus, with possible consequences for viral gene expression.

**Figure 5.**
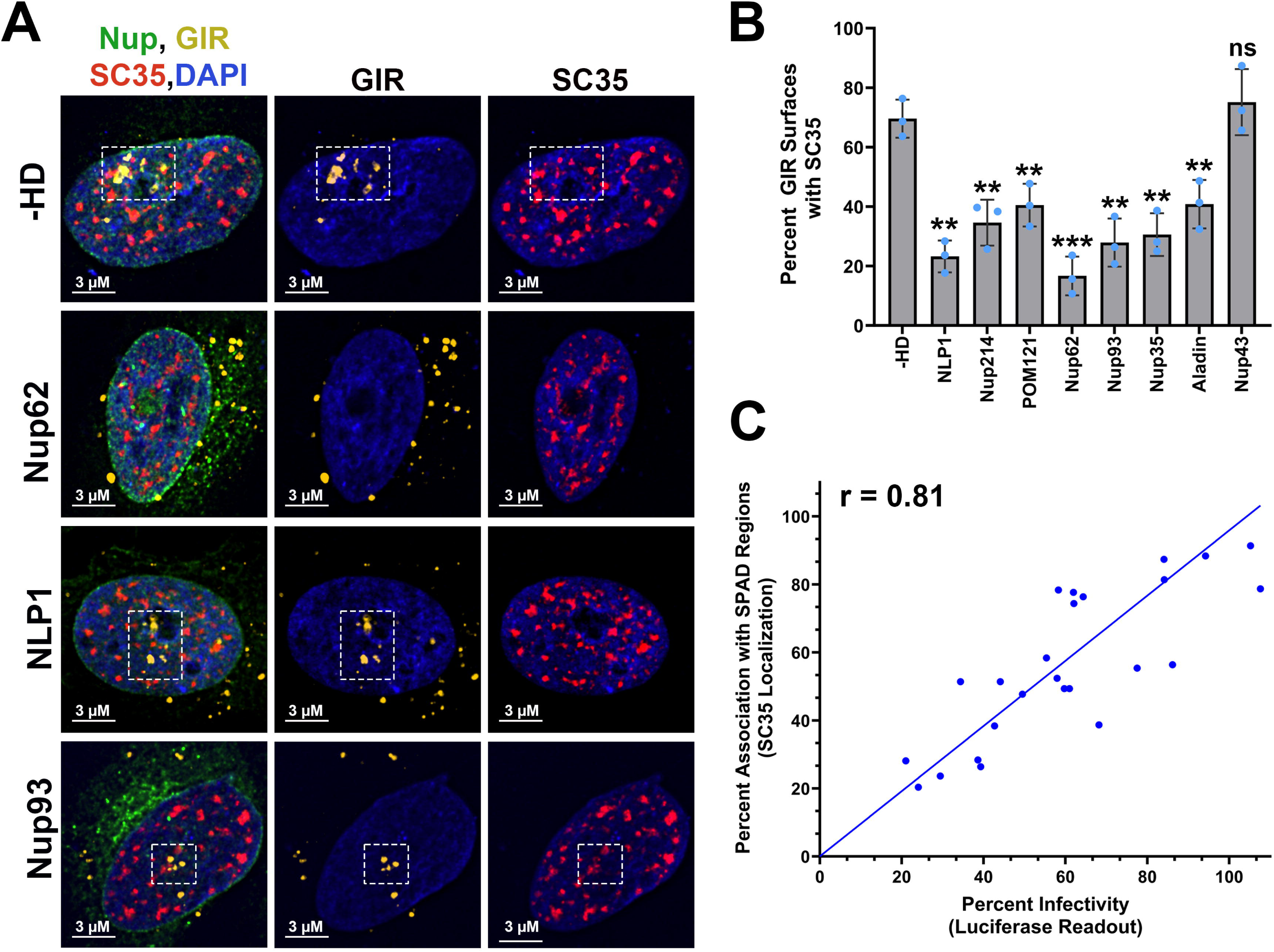
Nup blockades that do not impair nuclear entry reduce HIV-1 association with speckle-associated domains (SPADs). **(A)** Representative fluorescence images showing the localization of HIV-1 complexes (GIR, yellow) relative to nuclear speckles (SC35, red) following blockade of the indicated Nups (green). Nuclei were stained with DAPI (blue). Dashed boxes highlight nuclear GIR complexes that colocalize with SC35 in −HD controls but show little or no colocalization following Nup blockade. **(B)** Quantification of the percentage of nuclear GIR surfaces colocalizing with SC35-positive regions following the indicated Nup blockades using Imaris surface function. **(C)** Correlation between HIV-1 infectivity and the percentage of nuclear GIR associated with SC35-positive regions. The Pearson correlation coefficient (r) is indicated. In (B), colocalization of GIR with SC35 from three independent experiments are shown, and error bars represent standard deviation (SD). ***p<0.001, **p<0.01, ns-not significant.

### Depletion of NLP1 affects HIV-1 intranuclear trafficking and viral gene expression

Our inducible Nup blockade approach pointed to a role for individual Nups in events occurring post nuclear entry. To directly assess the contribution of these Nups to HIV-1 infection, we focused on NLP1 and examined whether siRNA mediated depletion of NLP1 resulted in a phenotype similar to that observed following its blockade. Depletion of NLP1 was confirmed by Western blotting (**Fig. 6A**). Consistent with our observations using the inducible NLP1 blockade, depletion of NLP1 reduced viral gene expression, with WT HIV-1 displaying greater sensitivity to NLP1 depletion than the capsid mutants N74D and P90A (**Fig. 6B**). Despite the reduction in viral gene expression, we did not observe a substantial decrease in late RT products, 2-LTR circles, or integrated viral DNA following WT HIV-1 infection on NLP1 depleted cells (**Fig. 6C**). We next asked whether depletion of NLP1 altered the trafficking of HIV-1 complexes within the nucleus, as observed following NLP1 blockade. While depletion of NLP1 did not substantially affect the nuclear accumulation of HIV-1 complexes (**Fig 6D and E**), we observed a reduction in their association with SC35-positive nuclear speckles (**Fig. 6F**). The similar phenotypes observed by using two independent approaches further support a role for NLP1 in post-nuclear entry events that contribute to efficient HIV-1 gene expression.

**Figure 6.**
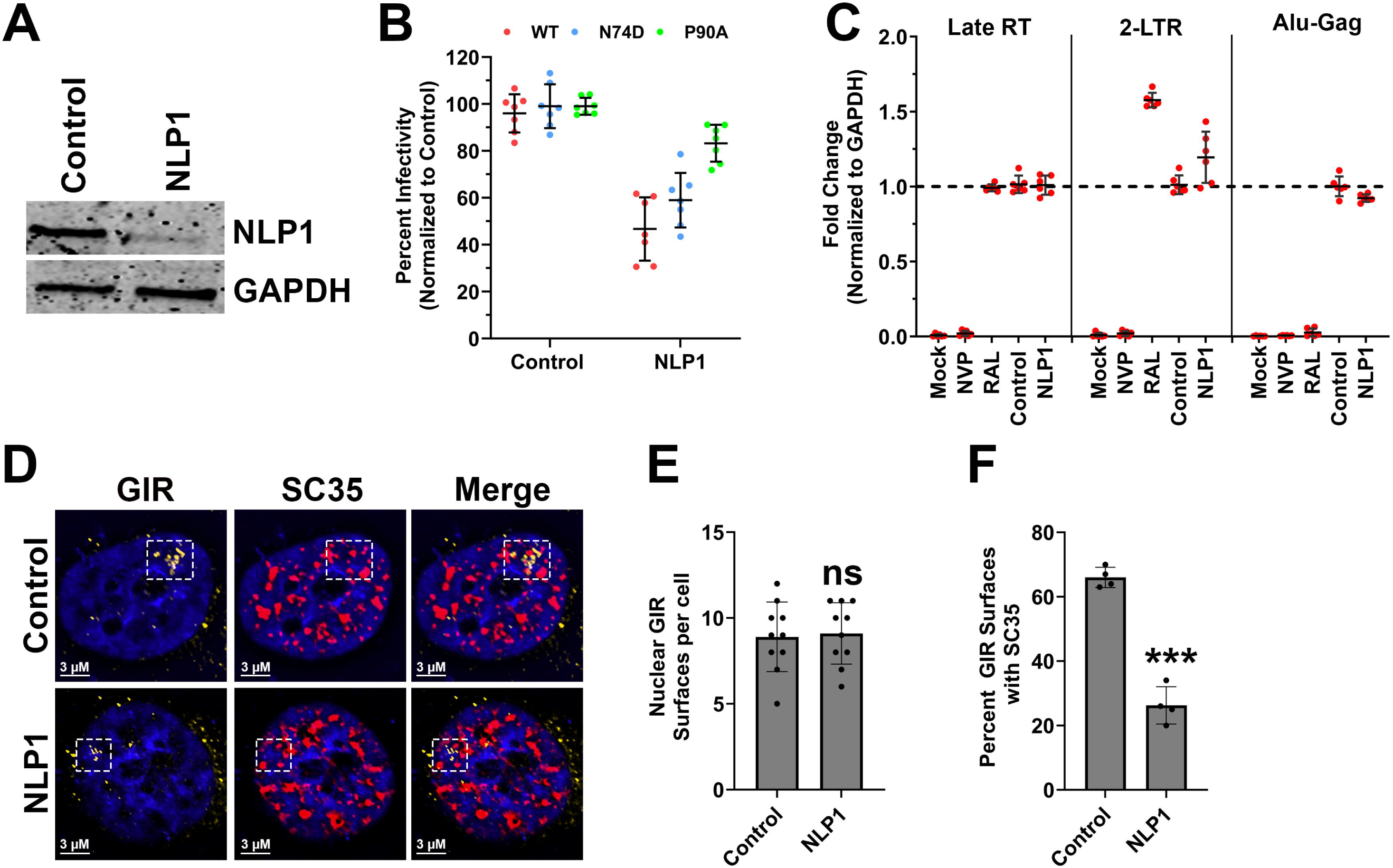
Depletion of NLP1 reduces HIV-1 infectivity and association with nuclear speckles without affecting nuclear entry or integration. **(A)** Western blot analysis confirming siRNA-mediated depletion of NLP1. GAPDH was used as a loading control. **(B)** Infectivity of WT HIV-1 and the capsid mutants N74D and P90A in control and NLP1-depleted HeLa cells. Infectivity was normalized to control siRNA treated cells. **(C)** Quantification of late reverse transcription products, 2-LTR circles, and integrated HIV-1 DNA in NLP1-depleted cells. Data are presented as fold changes relative to control knockdown cells following normalization to GAPDH. Nevirapine (NVP) and raltegravir (RAL) were included as controls. **(D)** Representative fluorescence images showing the localization of HIV-1 complexes (GIR, yellow) relative to nuclear speckles (SC35, red) in control and NLP1-depleted HeLa cells. Nuclei were stained with DAPI (blue). Dashed boxes highlight nuclear GIR complexes showing reduced colocalization with SC35 upon NLP1 depletion. **(E)** Quantification of the number of nuclear GIR surfaces per cell. Data representative of two independent experiments. **(F)** Percentage of nuclear GIR surfaces colocalizing with SC35. Data from two independent experiments. Error bars represent standard deviation (SD). ***p<0.001, ns-not significant.

## Discussion

The nuclear pore complex (NPC) is essential for HIV-1 nuclear entry, but the contributions of individual nucleoporins to infection are not fully understood. In this study, we expanded our previously established inducible NPC blockade system (24) to examine the requirements for different nucleoporins during HIV-1 infection. Our findings show that WT HIV-1 and capsid mutants have different sensitivities to individual Nup blockades (**Fig 1**). We also identified nucleoporins whose blockade reduced viral gene expression without significantly affecting nuclear entry or integration, suggesting that certain NPC components may influence events beyond nuclear import. Our previous study showed that WT HIV-1 is highly sensitive to NUP62 blockade, whereas the capsid mutants N74D and P90A are less sensitive (24). Here, we found that this pattern was not shared by all nucleoporins. Blockade of several Nups inhibited the capsid mutants more strongly than WT HIV-1, particularly the P90A mutant, while several other Nups showed the opposite pattern (**Fig 2C-I**).

Although we did not evaluate the extent to which individual Nup blockades affect the nuclear import of other cargoes, our previous findings showed that NUP62 dimerization prevents the nuclear accumulation of estrogen receptor (24). The observation that NUP62 blockade does not substantially inhibit nuclear import or infection by HIV-1 bearing the P90A mutation raises the possibility that this mutant utilizes NPCs that are less susceptible to NUP62 crosslinking. One possible explanation is that WT and mutant viruses engage NPCs with different compositions or functional properties. Previous studies have shown that capsid interactions with CPSF6 and CypA influence HIV-1 nuclear entry and intranuclear trafficking (21, 23, 28, 29, 40, 41), but the nature of these different nuclear import pathways has remained unclear. NPC heterogeneity has previously been proposed to influence HIV-1 nuclear entry and sensitivity to the restriction factor MX2 (35). Our findings extend these observations by showing that disrupting these interactions can also change the sensitivity of HIV-1 to blockade of specific nucleoporins, although our results do not directly establish that the viruses use distinct NPC populations. Additionally, inducible Nup blockade may affect local NPC organization or transport functions, and differences in blockade sensitivity should not be interpreted as evidence of direct capsid binding to each nucleoporin. Differences in how viral complexes interact with individual nucleoporins could also explain their sensitivity to blockades. Nevertheless, the different responses of WT and mutant viruses support the possibility that HIV-1 can use more than one route through the NPC.

Another important finding was that blockade of certain nucleoporins reduced viral gene expression without a corresponding decrease in 2-LTR circle formation (**Fig 3A and B**) or nuclear entry of viral complexes (**Fig 3C**). Further analysis showed that Aladin blockade reduced the levels of viral DNA integrated in proximity to Alu elements, whereas NLP1 and NUP93 blockade did not significantly affect integration despite reduced viral gene expression (**Fig 4C**). These findings suggest that some nucleoporins may influence events occurring post nuclear entry. In particular, the effects of NLP1 and NUP93 cannot be explained by a measurable reduction in the overall amount of integrated viral DNA. Previous studies have shown that HIV-1 complexes traffic toward nuclear speckles and preferentially integrates close to transcriptionally active genomic regions (25, 26). Capsid interactions with CPSF6 are important for this process (26, 28–30). We found that blockade of NLP1 and NUP93 reduced the association of HIV-1 complexes with SC35-positive nuclear speckles (**Fig 5A and B**). This change in the intranuclear localization of viral complexes was accompanied by reduced viral gene expression, despite little effect on nuclear entry or integration. These observations raise the possibility that certain nucleoporins or nuclear entry pathways influence HIV-1 positioning within the nucleus. However, our experiments do not establish whether the reduced association of viral complexes with nuclear speckles directly contributes to the reduction in viral gene expression observed in this study. The role of NLP1 during HIV-1 infection was examined by both NLP1 induced dimerization and by siRNA-mediated depletion (**Fig 6**), both of which resulted in reduced HIV-1 infection. This provides independent evidence for their involvement in productive infection, and further studies will be needed to determine how NLP1 influences viral gene expression.

Overall, our findings show that HIV-1 has different requirements for individual NPC components and that these requirements are influenced by capsid interactions with host factors. Importantly, the effects of certain Nup blockades extend beyond nuclear entry, affecting viral integration, intranuclear positioning, and gene expression. These findings suggest that individual components of the NPC contribute not only to HIV-1 nuclear import but also to subsequent events required for productive infection.

## Materials and Methods

### Cell culture and drugs

HeLa cells were maintained in Dulbecco’s modified Eagle medium (DMEM, Corning) supplemented with 10% tetracycline-free fetal bovine serum (Corning), 1000 U/mL penicillin, 1000 U/mL streptomycin, and 10 µg/mL ciprofloxacin hydrochloride. Nevirapine (NVP; Sigma-Aldrich, SML0097) and raltegravir (RAL; Sigma-Aldrich, SML3670) were used as inhibitors of HIV-1 reverse transcription and integration, respectively. The B/B Homodimerizer (HD; Takara Bio, 635059) was used to induce dimerization of the Nup-DG fusion proteins.

### Nucleoporin dimerization constructs

The hNUP62-Fv-eGFP for constitutive expression of Nup62 blockade described in (24) is available through Addgene (Plasmid #139683). To avoid continuous expression of Nup fusion proteins at the nuclear envelope, we used a doxycycline-inducible expression system in the present study. ORFs encoding human Nups were obtained from Dharmacon or previously published constructs available through Addgene. The Nup-DG constructs were generated in the doxycycline-inducible lentiviral vector pCW57 (Addgene, plasmid #71782). All constructs were verified by DNA sequencing, and localization of the Nup-DG fusion proteins to the nuclear envelope was confirmed by fluorescence microscopy (**Supplementary Fig. 1**).

### Virus and vector production

HIV-1 particles carrying wild-type (WT) capsid or the capsid mutations N74D and P90A were generated using the corresponding p8.9NdSB constructs (kindly provided by Dr. Jeremy Luban, University of Massachusetts Medical School) (42). To generate pseudotyped reporter virus, 293T cells seeded on 15cm dish were transfected with 8 ug p8.9NdSB WT or mutants, 5 µg pCMV-VSVg and 12 µg of transfer plasmid pLVX-Firefly Luciferase using polyethylenimine (PEI, MW 25000 Polysciences). To generate fluorescently labeled HIV-1, 293T cells on a 10cm dish with 3 µg Gag-Integrase-mRuby (GIR), 5 µg R7ΔEnvGFP, and 2 µg pCMV-VSVg using PEI. Viruses were concentrated by spinning at 4°C overnight at 5000xg.

### CRISPR knockout and stable cell line generation

Cyclophilin A and CPSF6 knockout HeLa cells were generated by using LentiCRISPRv2 (Addgene plasmid 52961), a gift from Feng Zhang (43). Guide RNA (gRNA) targeting CypA and CPSF6 are described in (44). The gRNAs were annealed and cloned into LentiCRISPRv2. To generate stable HeLa cell lines expressing the different Nup blockade variants, cells were transduced with doxycycline inducible Nup vectors containing a puromycin resistance cassette. To generate viral vectors harboring the Nup-DmrB-2xGFP fusions, 293Ts seeded on 10cm dish were transfected with 4.5 µg of pCW57 Nup-DmrB-2xGFP / LentiCRISPR vector, 3.5µg of packaging plasmid psPAX and 2 µg of pCMV-VSVg. Viruses were harvested 48 hours post transfection and were used to transduce HeLa cells. Stable cell lines were subsequently selected beginning 48 hours post-transduction using 1 µg/mL puromycin. Nup blockade cell lines were passaged a maximum of 10 times before a fresh stable cell line generation was performed.

### HIV-1 Nuclear Import Kinetic (NIK) Assay

NIK assay performed as described before (24, 45). Briefly, cells stably expressing the hNUP62-Fv-eGFP construct were seeded in 48-well plates, with separate wells for each time point. Prior to infection, cells were treated with aphidicolin to arrest cell division and prevent nuclear envelope breakdown during infection. Cells were then synchronously infected with VSV-G-pseudotyped HIV-1 carrying either WT or mutant capsids. To determine the kinetics of nuclear entry, the homodimerizing drug (HD) was added either immediately following synchronized infection (0 h) or at different time points post-infection. Cells were maintained in the presence of HD until 24 hours, irrespective of the time of drug addition. Following HD treatment, the HD containing medium was removed, and cells were washed and replenished with fresh medium. Infection levels were measured 48 hours following synchronized infection and normalized to the corresponding untreated (−HD) controls.

### HIV-1 Infection assays

Synchronized infection was performed as described previously (46) by virus spinoculation at 1200 × *g* and 16°C for 2 hours. Following spinoculation, the virus containing medium was removed and replaced with fresh medium pre-warmed to 37°C. Infectivity was measured at 72 hours post-infection by quantifying firefly luciferase activity using an in-house luciferase assay with D-luciferin (Thermo Fisher Scientific, L2916) as the substrate on a GloMax plate reader (Promega). For the Nup blockade experiments, cells harboring a doxycycline-inducible system were treated with 1 µg/mL doxycycline (Dox) for 48 hours. 24 hours after the addition of Dox, cells were also treated with 5 µg/mL aphidicolin. Following the 48-hour Dox treatment, synchronized infection was performed using the spinoculation method described above. Immediately after infection, the medium was replaced with fresh medium containing a homodimerizing (HD) drug. This HD containing medium was replaced after 24 hours, and viral infectivity was measured 72 hours following the initial synchronized infection.

### Western Blotting

Cell lysates were prepared by lysing cells with NP-40 lysis buffer (100mM Tris pH 8.0, 1% NP-40, 150 mM NaCl) containing protease inhibitor cocktail (Roche) for 10 minutes on ice. Following incubation, lysates were spun down at 13,000 rpm for 10 min and supernatant collected for western blot analysis. In brief, 2x Laemmli sample buffer was added to the lysed sample and incubated at 100°C for 5min. Protein concentration was measured using Pierce BCA protein assay kit (Thermo Scientific) and equal amount of protein was loaded on to a 4-15% gradient gel (Bio-Rad). Upon separation, the proteins were transferred to nitrocellouse membrane (Bio-Rad). Membranes were probed using specific primary antibodies and then probing with secondary antibodies conjugated to Horseradish Peroxidase (HRP) (Thermo Scientific). Antibody complexes were detected using SuperSignal™ West Femto Chemiluminescent Substrate (Thermo Scientific). Chemiluminescence was detected using the ChemiDoc^TM^ Imaging System (Bio-Rad).

### Antibodies and indirect immunofluorescence

Cells were blocked with 5% donkey serum in PBS and permeabilized with 0.1% Triton X-100 for 10 min. Following washing with PBS, cells were incubated with a primary antibody against SC35 (Abcam, ab11826) for 2 h at room temperature. Cells were then washed and stained with an Alexa Fluor 647-conjugated secondary antibody (Jackson ImmunoResearch) and DAPI (Sigma-Aldrich). Coverslips were mounted, and images were acquired using widefield deconvolution fluorescence microscopy. The antibody against NLP1 (NUPL2) used for Western blotting was purchased from Proteintech (16587-1-AP).

### RNAi interference

Control siRNA (sc-37007) and siRNA targeting human NLP1 (NupL2, sc-89655) were obtained from Santa Cruz Biotechnology, NC. siRNAs were transfected into HeLa cells plated on 24 well plate using Santa Cruz Biotechnology siRNA transfection reagent (sc-29528) as per the manufactures protocol. 24h after the siRNA transfection, cells were infected with HIV-1 reporter virus. Western blotting was performed after 24h post siRNA transfection to monitor knockdown efficiency of the siRNA.

### Microscopy and image acquisition

Z-stack images were acquired using a DeltaVision widefield fluorescence microscope (Applied Precision, GE) equipped with a CoolSNAP HQ digital camera (Photometrics), an Insight SSI solid-state illumination module (Applied Precision, GE), and a 100× objective lens with a numerical aperture of 1.4. Images were also acquired using a Nikon Ti2 widefield fluorescence microscope equipped with an ORCA-Fusion Gen-III sCMOS camera (Hamamatsu) and a D-LEDI fluorescence LED illumination system (Nikon). Images acquired using the DeltaVision microscope were deconvolved using SoftWoRx software (Applied Precision, GE), while images acquired using the Nikon Ti2 microscope were deconvolved using the deconvolution function in NIS-Elements software (Nikon). Identical image acquisition conditions were maintained for all samples within each experiment. Following deconvolution, images were analyzed using Imaris 8.4.1 (Bitplane). An algorithm was developed using the surface function in Imaris to generate surfaces around the signals of interest and measure the maximum fluorescence intensity within these surfaces in all channels. The same algorithm was applied to all images within each experiment.

### Quantitative PCR

RT-PCR was performed to determine the late reverse transcription (Late RT), 2-LTR and integrated viral products on samples harvested 24 hours post synchronized infection. Primer targeting the firefly luciferase (FLuc) reporter in the viral reporter construct was used to quantify Late RT, FLuc Fwd, 5’-GCGCGGAGGAGTTGTGTT-3’ and FLuc rev, 5’-TCTGATTTTTCTTGCGTCGAGTT-3’. 2-LTR primers are described previously (47). GAPDH primers were used as a housekeeping gene for normalization. In brief, genomic DNA from cells was extracted following the DNeasy Blood and Tissue Kit protocol (Qiagen). DNA concentration was determined and equal amount of DNA was digested with Dpn1 (New England BioLabs) before performing RT-PCR. Viral integration following Nup blockade was measured using a modified version of the previously described Alu-LTR nested PCR assay (48). The assay was modified to detect the FLuc reporter sequence instead of the viral LTR while retaining the Alu-based amplification and lambda-specific detection strategy described previously. GAPDH was used as an internal control for normalization. All samples were normalized to their respective −HD controls, and relative fold changes were calculated using the comparative Ct (2⁻ΔΔCt) method.

### Statistical Analysis

GraphPad Prism version 10.00 (GraphPad Software, Inc.) was employed for statistical analysis, linear regression analysis and to make graphs. Statistical significance was assessed using the One-Way or Two-way ANOVA and Bonferroni posttest. P<0.05 was considered significant in our experiments. Data represented as mean +/-SD or +/-SEM depending on the graph.

## Acknowledgements

EC was supported by R01 AI162694-01A1 and R01 AI162694. AD was supported by Pittsburg Center for HIV Protein Interaction (PCHPI) Career development award (CDA) through NIH U54AI170791.

---

**Supplementary Figure 1.** Nuclear envelope localization of the NPC blockade constructs. Representative fluorescence images of HeLa cells expressing the indicated Nup blockade constructs. Localization of each construct to the nuclear envelope was assessed by monitoring GFP fluorescence. The constructs are grouped according to the location of the corresponding Nups within the NPC, as illustrated in the schematic above. Scale bars represent 8 µM.

**Supplementary Figure 2. Blockade of most Nups has minimal effects on HIV-1 reverse transcription.** Late reverse transcription (Late RT) products were quantified by quantitative real-time PCR using primers targeting the firefly luciferase reporter gene in the viral genome. Data are presented as fold changes relative to the respective −HD controls, as indicated by the dashed line. Mock-infected cells, nevirapine (NVP), and raltegravir (RAL) treatments were included as controls. Data from three independent experiments performed in duplicate are shown, with each dot representing an individual replicate. Error bars represent standard deviation (SD).

## References

1. M. Yamashita, M. Emerman, Capsid is a dominant determinant of retrovirus infectivity in nondividing cells. J Virol 78, 5670–5678 (2004).

2. M. Yamashita, O. Perez, T. J. Hope, M. Emerman, Evidence for direct involvement of the capsid protein in HIV infection of nondividing cells. PLoS Pathog 3, 1502–1510 (2007).

3. E. M. Campbell, T. J. Hope, HIV-1 capsid: the multifaceted key player in HIV-1 infection. Nat Rev Microbiol 13, 471–483 (2015).

4. G. J. Bedwell, A. N. Engelman, Factors that mold the nuclear landscape of HIV-1 integration. Nucleic Acids Res 49, 621–635 (2021).

5. A. Guedan, E. R. Caroe, G. C. R. Barr, K. N. Bishop, The Role of Capsid in HIV-1 Nuclear Entry. Viruses 13 (2021).

6. V. Zila et al., Cone-shaped HIV-1 capsids are transported through intact nuclear pores. Cell 184, 1032–1046 e1018 (2021).

7. J. P. Kreysing et al., Passage of the HIV capsid cracks the nuclear pore. Cell 188, 930–943 e921 (2025).

8. Z. Hou et al., HIV-1 nuclear import is selective and depends on both capsid elasticity and nuclear pore adaptability. Nature microbiology 10, 1868–1885 (2025).

9. T. G. Muller, V. Zila, B. Muller, H. G. Krausslich, Nuclear Capsid Uncoating and Reverse Transcription of HIV-1. Annu Rev Virol 9, 261–284 (2022).

10. T. G. Muller et al., HIV-1 uncoating by release of viral cDNA from capsid-like structures in the nucleus of infected cells. eLife 10 (2021).

11. S. Schifferdecker et al., Direct Capsid Labeling of Infectious HIV-1 by Genetic Code Expansion Allows Detection of Largely Complete Nuclear Capsids and Suggests Nuclear Entry of HIV-1 Complexes via Common Routes. mBio 13, e0195922 (2022).

12. M. Beck, E. Hurt, The nuclear pore complex: understanding its function through structural insight. Nature reviews. Molecular cell biology 18, 73–89 (2017).

13. G. Kabachinski, T. U. Schwartz, The nuclear pore complex--structure and function at a glance. Journal of cell science 128, 423–429 (2015).

14. I. Melcak et al., HIV-1 capsid interactions with Nuclear Pore Complex components support nuclear entry via affinity gradient. Proceedings of the National Academy of Sciences of the United States of America 123, e2534919123 (2026).

15. L. Fu et al., Nuclear pore passage of the HIV capsid is driven by its unusual surface amino acid composition. Nat Struct Mol Biol 32, 2476–2491 (2025).

16. G. Xue et al., The HIV-1 capsid core is an opportunistic nuclear import receptor. Nature communications 14, 3782 (2023).

17. L. Fu et al., HIV-1 capsids enter the FG phase of nuclear pores like a transport receptor. Nature 626, 843–851 (2024).

18. K. A. Matreyek, S. S. Yucel, X. Li, A. Engelman, Nucleoporin NUP153 phenylalanine-glycine motifs engage a common binding pocket within the HIV-1 capsid protein to mediate lentiviral infectivity. PLoS Pathog 9, e1003693 (2013).

19. A. J. Price et al., Host cofactors and pharmacologic ligands share an essential interface in HIV-1 capsid that is lost upon disassembly. PLoS pathogens 10, e1004459 (2014).

20. S. M. Bester et al., Structural and mechanistic bases for a potent HIV-1 capsid inhibitor. Science 370, 360–364 (2020).

21. K. Lee et al., Flexible use of nuclear import pathways by HIV-1. Cell Host Microbe 7, 221– 233 (2010).

22. A. Saito et al., Roles of Capsid-Interacting Host Factors in Multimodal Inhibition of HIV-1 by PF74. Journal of virology 90, 5808–5823 (2016).

23. T. Schaller et al., HIV-1 capsid-cyclophilin interactions determine nuclear import pathway, integration targeting and replication efficiency. PLoS pathogens 7, e1002439 (2011).

24. A. Dharan, N. Bachmann, S. Talley, V. Zwikelmaier, E. M. Campbell, Nuclear pore blockade reveals that HIV-1 completes reverse transcription and uncoating in the nucleus. Nature microbiology 5, 1088–1095 (2020).

25. A. R. Schroder et al., HIV-1 integration in the human genome favors active genes and local hotspots. Cell 110, 521–529 (2002).

26. A. C. Francis et al., HIV-1 replication complexes accumulate in nuclear speckles and integrate into speckle-associated genomic domains. Nature communications 11, 3505 (2020).

27. G. J. Bedwell, S. Jang, W. Li, P. K. Singh, A. N. Engelman, rigrag: high-resolution mapping of genic targeting preferences during HIV-1 integration in vitro and in vivo. Nucleic Acids Res 49, 7330–7346 (2021).

28. G. A. Sowd et al., A critical role for alternative polyadenylation factor CPSF6 in targeting HIV-1 integration to transcriptionally active chromatin. Proceedings of the National Academy of Sciences of the United States of America 113, E1054–1063 (2016).

29. V. Achuthan et al., Capsid-CPSF6 Interaction Licenses Nuclear HIV-1 Trafficking to Sites of Viral DNA Integration. Cell host & microbe 24, 392–404 e398 (2018).

30. R. C. Burdick et al., HIV-1 uncoating location dictates sites of integration. Nature communications 17 (2026).

31. T. Mourer et al., Capsid stabilization reprograms the nuclear fate of the HIV genome. Sci Adv 12, eaef9469 (2026).

32. N. Rohlfes et al., The nuclear localization signal of CPSF6 governs post-nuclear import steps of HIV-1 infection. PLoS pathogens 21, e1012354 (2025).

33. C. E. Zimmerli et al., Nuclear pores dilate and constrict in cellulo. Science 374, eabd9776 (2021).

34. A. P. Schuller et al., The cellular environment shapes the nuclear pore complex architecture. Nature 598, 667–671 (2021).

35. M. Kane et al., Nuclear pore heterogeneity influences HIV-1 infection and the antiviral activity of MX2. eLife 7 (2018).

36. M. Raices, M. A. D’Angelo, Nuclear pore complexes and regulation of gene expression. Curr Opin Cell Biol 46, 26–32 (2017).

37. P. Pascual-Garcia, M. Capelson, The nuclear pore complex and the genome: organizing and regulatory principles. Curr Opin Genet Dev 67, 142–150 (2021).

38. D. Takao et al., An assay for clogging the ciliary pore complex distinguishes mechanisms of cytosolic and membrane protein entry. Current biology: CB 24, 2288–2294 (2014).

39. P. K. Singh, G. J. Bedwell, A. N. Engelman, Spatial and Genomic Correlates of HIV-1 Integration Site Targeting. Cells 11 (2022).

40. C. R. Chin et al., Direct Visualization of HIV-1 Replication Intermediates Shows that Capsid and CPSF6 Modulate HIV-1 Intra-nuclear Invasion and Integration. Cell reports 13, 1717–1731 (2015).

41. Z. Ingram et al., Spatiotemporal binding of cyclophilin A and CPSF6 to capsid regulates HIV-1 nuclear entry and integration. mBio 16, e0016925 (2025).

42. A. De Iaco, J. Luban, Inhibition of HIV-1 infection by TNPO3 depletion is determined by capsid and detectable after viral cDNA enters the nucleus. Retrovirology 8, 98 (2011).

43. N. E. Sanjana, O. Shalem, F. Zhang, Improved vectors and genome-wide libraries for CRISPR screening. Nat Methods 11, 783–784 (2014).

44. L. Bulli et al., Complex Interplay between HIV-1 Capsid and MX2-Independent Alpha Interferon-Induced Antiviral Factors. Journal of virology 90, 7469–7480 (2016).

45. A. Dharan, E. M. Campbell, Monitoring HIV-1 Nuclear Import Kinetics Using a Chemically Induced Nuclear Pore Blockade Assay. Methods in molecular biology 2807, 141–151 (2024).

46. E. M. Campbell, O. Perez, J. L. Anderson, T. J. Hope, Visualization of a proteasome-independent intermediate during restriction of HIV-1 by rhesus TRIM5alpha. J Cell Biol 180, 549–561 (2008).

47. S. L. Butler, M. S. Hansen, F. D. Bushman, A quantitative assay for HIV DNA integration in vivo. Nature medicine 7, 631–634 (2001).

48. A. Brussel, P. Sonigo, Analysis of early human immunodeficiency virus type 1 DNA synthesis by use of a new sensitive assay for quantifying integrated provirus. Journal of virology 77, 10119–10124 (2003).

