## Supplementary figures and images for "Inducible nucleoporin blockades reveal distinct nuclear import pathways which differentially impact post-nuclear import steps of infection"

### Supplementary Fig.1

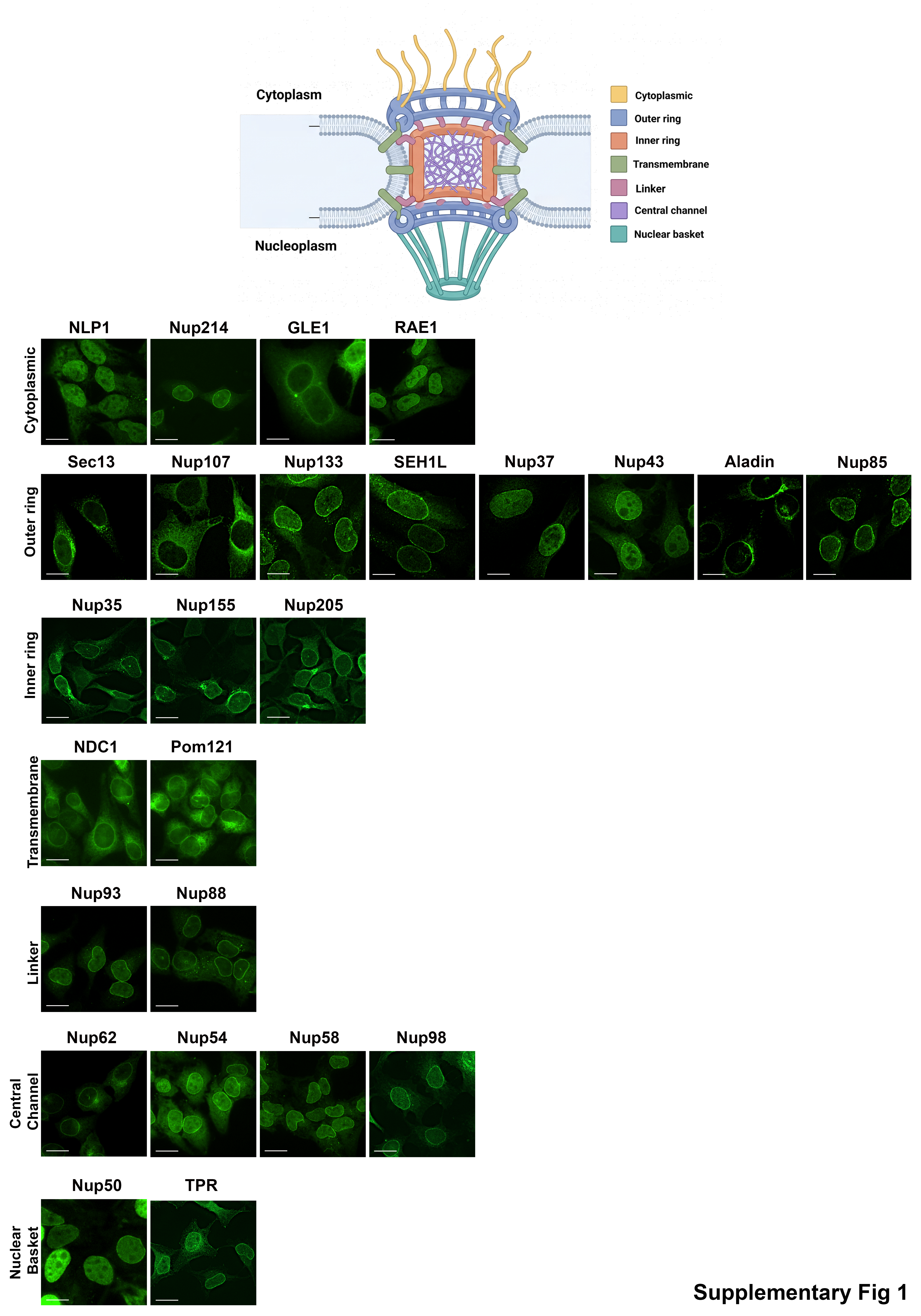

### Supplementary Fig. 2

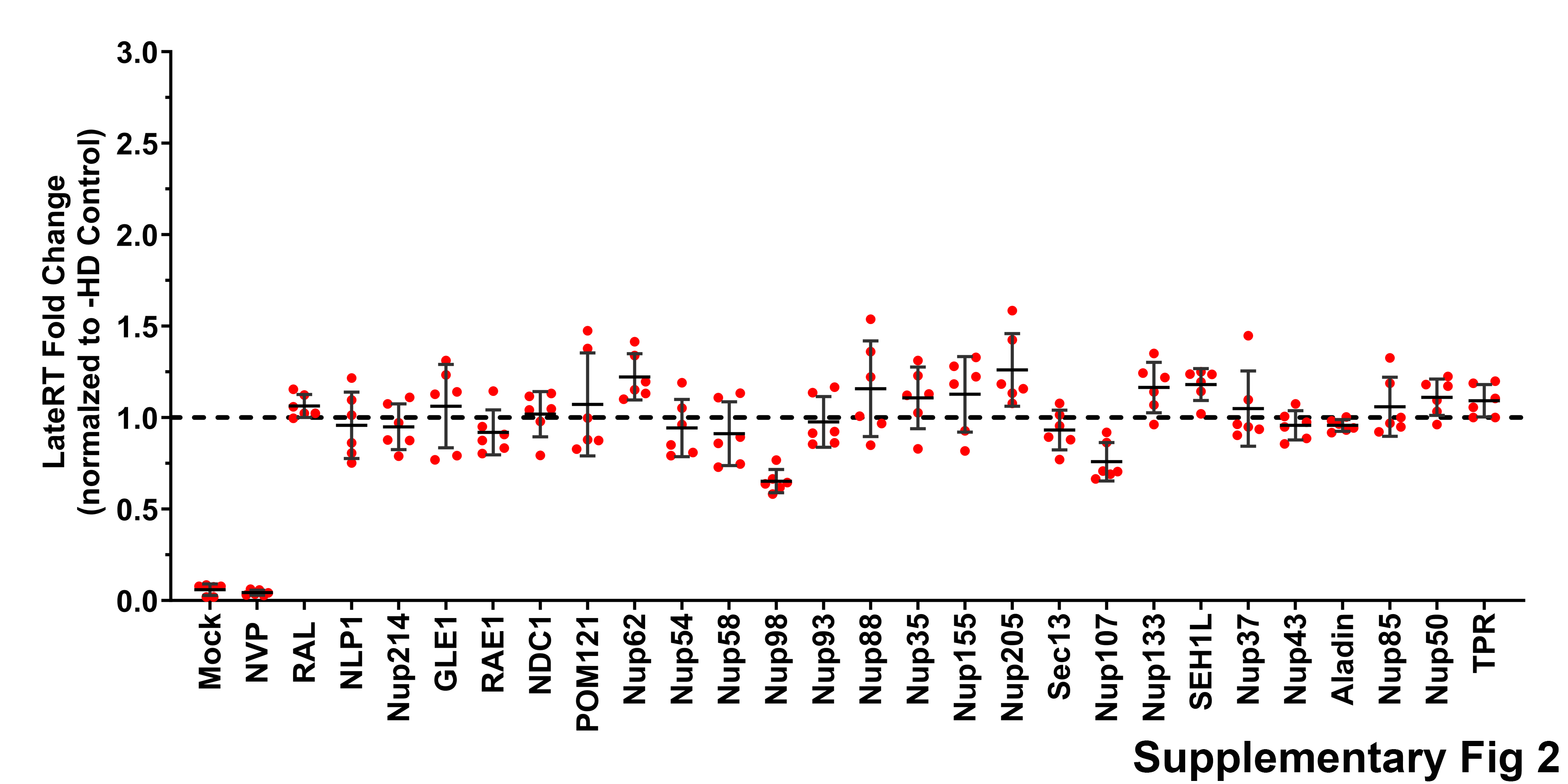
